# AI-guided antigen discovery from human tissue-derived T cell receptors of unknown specificity

**DOI:** 10.64898/2026.12.11.773153

**Authors:** Vishal Singh, Luming Yang, Sohret Meryem Gokcek, Leeana D. Peters, Jennifer Yu Oliver, Todd M. Brusko, Munir Akkaya, Alper Yilmaz, Billur Akkaya

**Author notes:** Correspondence: Billur Akkaya, Alper Yilmaz, Munir Akkaya. Vishal Singh and Luming Yang contributed equally. Munir Akkaya, Alper Yilmaz and Billur Akkaya jointly supervised this work.

## Abstract

Connecting T cell receptor (TCR) sequences to antigenic targets remains a central challenge in human immunology, particularly when antigen origin is unknown. Here we applied TRIM, our new generative AI algorithm, to full paired TCRαβ variable-region sequences of 12 expanded CD8 T cell clonotypes predominantly displaying signatures of chronic antigen stimulation in pancreatic-draining lymph nodes of 9 donors with or without type 1 diabetes. Using donor-specific HLA class I binding predictions, we explored self, microbial and noncanonical antigen candidates. We recovered 9 established islet epitopes absent from the available training reference, including a ZnT8 epitope generated by distinct receptors. We identified candidate molecular mimics between human and microbial proteins. Structural modeling suggested shared TCR contacts for a human–microbial pair. Hybrid-compatible short-fragment matches were nearly as common in shuffled as in generated peptides. These findings establish a computational strategy for receptor-directed antigen discovery in human tissues without predefined antigen libraries.

## Introduction

Single-cell sequencing links clonal expansion and transcriptional state to paired T cell receptor (TCR) sequences in human tissues, but it usually leaves the antigenic targets of those clones unresolved.^1^ In infectious diseases and cancer, antigen searches can often be guided by pathogen sequences or tumor-associated mutations. In autoimmunity, however, T cells may recognize unmodified self-peptides, altered or noncanonical self-peptides, and microbial peptides that cross-react with self.^2–4^ It is therefore difficult to narrow the antigen search in advance.

Mass spectrometry-based immunopeptidomics has expanded our knowledge of the peptides presented by HLA molecules across human tissues.^5,6^ Although these studies identify naturally presented peptides, they do not directly establish which TCRs recognize them. Experimental approaches such as T-Scan enable antigen discovery for individual TCRs but are limited by the antigen libraries used for screening.^7^ Generative AI offers a complementary approach, in which the search begins with the receptor sequence without prior assumptions about the identity or biological origin of its ligands. A single TCR can recognize many different peptides that share key features of their interaction with the receptor.^8,9^ Recent computational advances have made it possible to model these relationships, generate candidate peptide ligands and design peptides that activate defined TCRs.^10–13^ However, the performance of computational predictions remains dependent on the training data and how the models are evaluated.^14^

Here, we selected type 1 diabetes (T1D) as a setting in which to explore antigen discovery in human autoimmunity. CD8 T cells recognizing islet antigens have been identified in human insulitic lesions, and T cells isolated from diabetic islets recognize several β-cell proteins.^15,16^ Islet-reactive T cells are also found in individuals without diabetes, raising questions about the relationship between antigen specificity, tissue localization and disease.^17,18^ Recent single-cell studies have identified expanded CD8 T cell clonotypes and characterized their transcriptional states in human pancreatic-draining lymph nodes (pLNs).^19^ The availability of paired TCR sequences from this anatomical compartment in donors with and without T1D provides an opportunity to investigate the antigenic landscape of tissue-associated T cells in both health and disease.

The extensive literature on islet autoantigens provides a biological reference for evaluating receptor-guided antigen discovery. Published class I epitopes from preproinsulin, GAD65, ZnT8 and IA-2, among others, provide defined peptide sequences and, in many cases, experimentally determined HLA restrictions.^20^ Immunopeptidomic studies of human β cells and pancreatic islets have also identified naturally presented peptides beyond established autoantigens, including peptides arising from inflammatory responses and secretory protein processing.^18,21,22^ Furthermore, hybrid insulin peptides have been detected in human islets,^23,24^ and individual TCRs can recognize both self and microbial peptides.^3,4^ These observations provide a biological basis for exploring conventional self, altered self, noncanonical and microbial peptides, as well as potential molecular mimicry, without limiting the search to known islet antigens.

In this study, we report the first application of TRIM, our newly developed generative AI model,^25^ to a human tissue cohort of TCRs of unknown specificity. Starting with the full paired TCRαβ variable-region sequences of expanded CD8 T cell clonotypes, we generated candidate peptide antigens and prioritized them based on predicted binding to each donor’s HLA class I molecules. We investigated the potential origins of these peptides, their relationship to previously characterized epitopes and their proximity to the available training reference. We further asked whether distinct receptors generate common antigen candidates, whether antigen candidates are shared between donors with and without T1D, and whether receptor-guided peptide generation can uncover potential links between self and microbial antigens. This approach allows us to explore the antigenic landscape of individual TCRs directly from human tissue sequencing data without restricting discovery to predefined antigen libraries.

## Methods

### Donors, pancreatic-draining lymph nodes and T cell clonotypes

We analyzed paired αβ TCR sequences from expanded CD8 T cell clonotypes in the human pLN study by Peters and colleagues.^19^ Tissues were collected through the Network for Pancreatic Organ donors with Diabetes (nPOD) under University of Florida protocol IRB201600029. The parent study’s expression and TCR sequencing data are available in GEO (GSE298811). Selection of T1D donors in the parent study favored higher-risk HLA genotypes, shorter disease duration and insulitis. For this secondary analysis, we used paired receptor records linked to donor identity, clone size and available class I HLA typing. A clonotype was identified within a donor by its paired receptor sequence, including the complementarity-determining region 3 (CDR3) of each chain. Clone size was the number of cells assigned to that clonotype in the processed single-cell dataset.

The original T1D clonotype selection targeted expanded clones represented by 5–8 cells in the single-cell dataset. The panel analyzed here comprised 7 clonotypes from donors 6457, 6550, 6551, 6578 and 6579; clonotype 6550 c01 was not included due to atypical MAIT-like features. The comparison panel comprised 5 clonotypes from donors without diabetes (6374, 6482, 6493 and 6586). We used cell-state annotations from the original single-cell study,^19^ linking the 5 non-diabetic clonotypes to exhausted CD8 T cells (Tex) by donor identity and both CDR3 sequences. The T1D panel included 6 Tex clonotypes and 1 effector CD8 T cell (Teff) clonotype.

### Receptor-conditioned peptide generation and donor HLA prioritization

TRIM is a two-stage generative model in which a peptide language model is first trained on peptide sequences and subsequently conditioned on TCR sequences.^25^ A shared Evolutionary Scale Modeling 2 (ESM-2) encoder^34^ represents the α and β chains, and bidirectional cross-attention integrates their representations before peptide generation. Training resources include the Immune Epitope Database (IEDB), VDJdb and McPAS-TCR.^35–37^ We used the pretrained model without retraining on this cohort. The full paired α- and β-chain variable-domain sequences were used for all 12 clonotypes in both cohorts. Each run sampled 5,000 peptides at temperature 1.2, with top-k sampling (k = 20) and seed 42. HLA allele identity was not an input to the generator.

We retained peptides of 8–11 residues composed of standard amino acids and collapsed duplicate sequences within each clonotype. After generation, we prioritized peptides with a NetMHCpan 4.1b eluted-ligand percentile rank ≤2.0% for at least 1 typed HLA-A, HLA-B or HLA-C allele of the corresponding donor.^38^ Missing HLA loci were not imputed. In the typing records used for this analysis, HLA-C typing was unavailable for donor 6457 (T1D) and donors 6482 and 6493 (non-diabetic); both HLA-B and HLA-C typing were unavailable for donor 6374 (non-diabetic). Shared peptides were counted once per donor and once per pooled cohort. We retained the full HLA-filtered set and recorded exact matches to the 1,716 distinct peptides in the available training reference. The primary analyses excluded exact matches; a separate sensitivity analysis also excluded sequences within 2 substitutions of any same-length peptide in that reference.

### Receptor distances and overlap between peptide sets

For the 7 T1D clonotypes, paired TCR distances were computed using tcrdist3, summing α- and β-chain distances from the observed CDR3 sequences and the V-gene-encoded CDR1, CDR2 and CDR2.5 regions with the default loop weights.^39^ Peptide-set similarity was the Jaccard index, the number of distinct retained peptides shared by 2 clonotypes divided by the number in their union. Similarity between typed class I HLA allele sets was calculated using the same index. TCRs and peptide sets were clustered separately using TCR distances and peptide-set Jaccard distances (1 − Jaccard similarity), respectively. Both dendrograms used average linkage with optimal leaf ordering. Each peptide was counted once in the intersection defined by the exact set of clonotypes that generated it.

### Human, islet and microbial references

The protein searches used UniProtKB/Swiss-Prot release 2026_04, with canonical sequences and selected isoforms.^40^ The human reference contained 42,560 protein records, including islet proteins. The microbial reference contained 424,143 reviewed records after exclusion of animals and green plants. It included bacteria, archaea, viruses, fungi and other eukaryotes outside those clades. All peptides were searched with PEPMatch 1.17.2 and peptides passing the donor HLA filter were searched with BLASTP-short 2.17.0 against the same reference sequences.^41,42^ Exact matches and full-length ungapped matches at ≥80% identity were retained, allowing 1 substitution for 8- and 9-mers and 2 for 10- and 11-mers. BLAST searches required full query coverage, used a retrieval E-value limit of 200,000, no low-complexity masking and no composition-based score adjustment. We recorded gap-dependent alignments at ≥80% identity separately, counting gaps in the alignment length. Protein accession and residue coordinates identified each source location.

For islet epitope comparisons, we used 124 distinct class I sequences from the human islet epitope catalogue of James and colleagues.^20^ We compared each generated peptide with every reference of the same length, retaining exact matches and full-length ungapped matches at ≥80% identity. An exact match took precedence when counting exact and near-only categories. For reported human and microbial epitopes, publication-linked VDJdb records and IEDB positive human class I T cell assays for unmodified linear peptides of 8–11 residues were used.^35,36^ An allele-concordant microbial match required an exact epitope sequence and a published restricting allele matching a typed donor allele for which the peptide passed the binding filter at two-field resolution. The human protein, islet epitope, reported epitope and microbial categories could overlap.

### Two-fragment human sources and human–microbial pairs

We searched for potential two-fragment human peptide sources by testing every internal split that left at least 4 residues on each side. A split qualified if both fragments matched sequences in the human protein reference exactly. Each combination of 2 matching protein positions counted as one possible source-coordinate pair. For peptides with multiple qualifying splits, we used the split with the fewest coordinate pairs to summarize source ambiguity. Forward cis mappings place the first fragment before the second in the same protein, with at least 1 intervening residue; reverse cis mappings place the first fragment after the second without overlap. To estimate the background frequency of compatible splits, we shuffled each original peptide once, preserving length and amino acid composition. We derived a deterministic seed for each peptide using SHA-256, searched the original and shuffled sequences using the same criteria, and did not reapply HLA filtering to the shuffled sequences.

To identify potential human–microbial peptide pairs, we required sequence similarity between the generated peptide and each natural source fragment, as well as between the 2 natural fragments themselves. All 3 comparisons required ≥80% identity across the full length without gaps. Each distinct combination of generated, human and microbial sequences was counted as one triplet. We classified a pair as islet-autoantigen-linked if its human fragment mapped to ZnT8 (*SLC30A8*), preproinsulin (*INS*), GAD65 (*GAD2*), IA-2 (*PTPRN*), IGRP (*G6PC2*) or islet amyloid polypeptide (IAPP). Separately, co-occurrence of any human and any microbial evidence was measured. Within each length, the expected number under independence was the product of the 2 marginal counts divided by the number of eligible peptides. This calculation does not require alignment between the 2 source fragments.

### Structural modeling of candidate TCR–peptide–HLA complexes

We modeled 3 candidate complexes for clonotype 6578 c02 using TCRmodel2^26^ with the same paired TCR sequence and HLA-A*02:01: human ZnT8 173–181 (IQATVMIIV), human ZnT8 114–121 (FLLSLFSL) and *Escherichia coli* K-12 YnjB 9–16 (GLLSLFSL). The ZnT8 173-181 job was submitted through Tamarind Bio on 6 December 2026, and the two ZnT8-YnjB jobs were submitted through the University of Maryland TCRmodel2 web server on 10 December 2026. All runs used class I mode with automatic template selection and multiple sequence alignment (MSA) generation. The reported template IDs are listed in the Figure 7 Structural Supplement. The 2 natural peptides in the ZnT8–YnjB pair and the corresponding TRIM-generated peptide VLLSLFSL were evaluated for binding to HLA-A*02:01 using NetMHCpan. We retained the default model ranking by overall confidence (0.8 × global ipTM + 0.2 × pTM) and visualized the top-ranked model (rank 0) for each peptide in PyMOL Open-Source 3.2.0a0.post5859. The 2 models in the ZnT8–YnjB comparison were aligned on HLA Cα atoms. We recorded overall model confidence and TCR–pMHC interface predicted TM score (ipTM). A TCR–peptide residue pair was counted as a contact when the minimum distance between its heavy atoms was ≤4.0 Å. We also compared the recurrence of contacts across the 5 predicted models for each natural peptide.

### Donor context and statistical analysis

For each T1D donor, we compared autoantibody status for GAD65, IA-2, insulin and ZnT8 with the number of candidates matching published epitopes from the same antigen. We summarized rates per 1,000 distinct eligible peptides within each donor, counting each donor once per group. For the 2 human–microbial outcomes in Supplementary Fig. 2d, we compared ranks using all 126 allocations of the 9 donors to groups of 5 and 4, with two-sided P values adjusted by Holm’s method. For Fig. 2d, we calculated Spearman’s correlation across the 21 receptor pairs and permuted receptor labels within donors, reassigning corresponding rows and columns together (4 distinct assignments). For Fig. 4a, we compared each peptide with its composition-matched shuffle by two-sided exact McNemar tests and adjusted across the 2 peptide sets by Holm’s method. These are sequence-level comparisons: peptides generated from a single receptor are not independent biological replicates. The donor was the unit of inference for the 2 peptide-based comparisons in Supplementary Fig. 2d. Other peptide-based cohort contrasts, clusterings and observed-to-expected ratios are descriptive.

**Figure 1.**
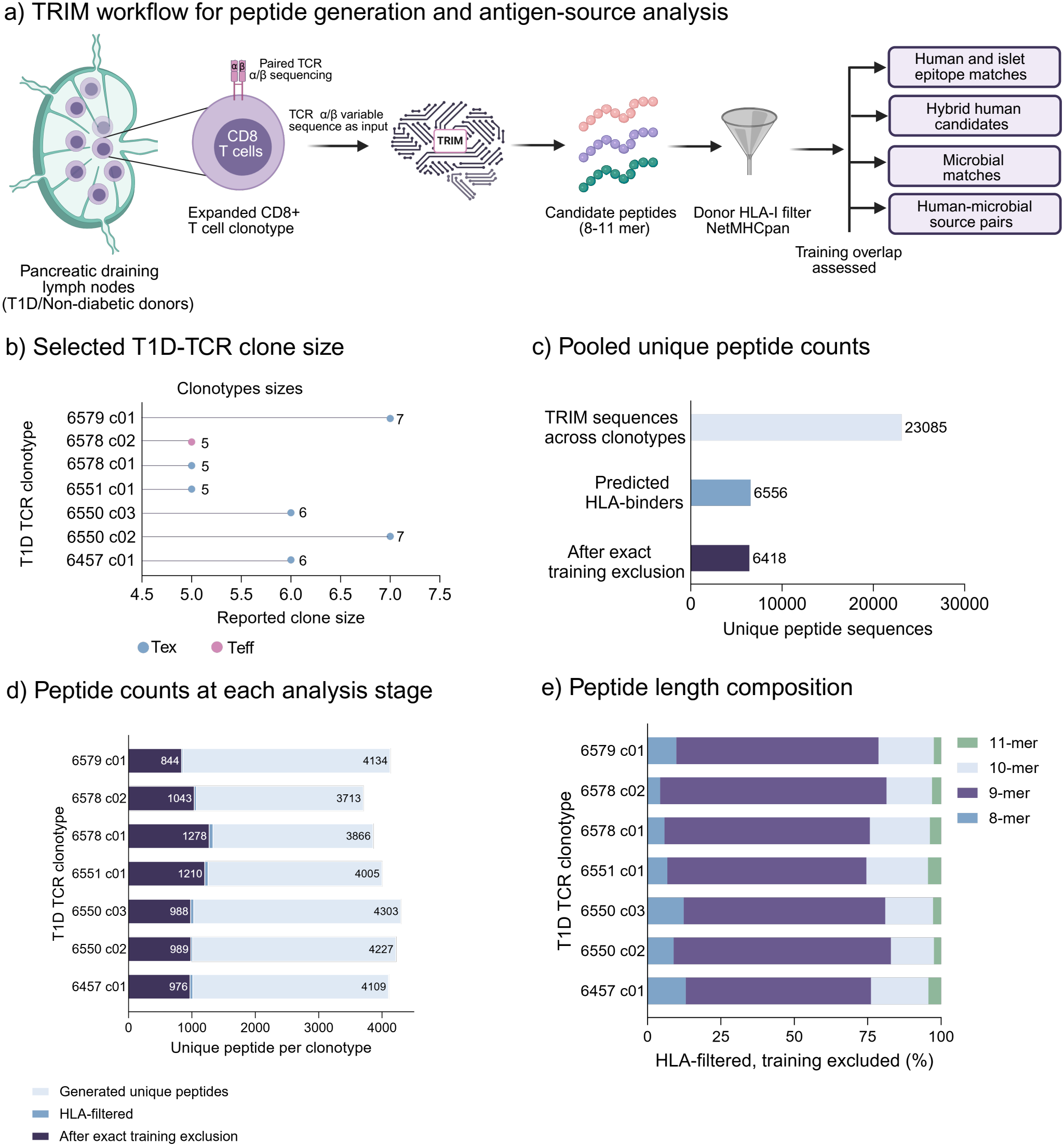
Receptor-guided generation focuses antigen discovery on donor HLA-compatible peptide candidates. (a) Study workflow. TRIM generated candidate peptides from the full paired α- and β-chain variable-domain sequences of expanded CD8 T cell clonotypes from pancreatic-draining lymph nodes. Peptides of 8–11 residues were then filtered for predicted binding to at least 1 typed donor HLA class I allele and evaluated against human protein, microbial protein and epitope references. (b) Clone sizes for 7 clones from 5 donors with type 1 diabetes (T1D). Each point is 1 clone. Of these, 6 were annotated as exhausted CD8+ T cells (Tex) and 1 as an effector CD8 T cell (Teff). (c) Pooled numbers of distinct peptides across the analyzed T1D outputs, after donor HLA filtering and after exclusion of exact matches to the available training reference. Peptides shared among clones count once in each pooled total. (d) Counts within each clone at the corresponding stages. (e) Length distribution of each clone’s HLA-prediction passing, training-filtered set. Panels b–e summarize the T1D clonotypes and their generated peptides.

**Figure 2.**
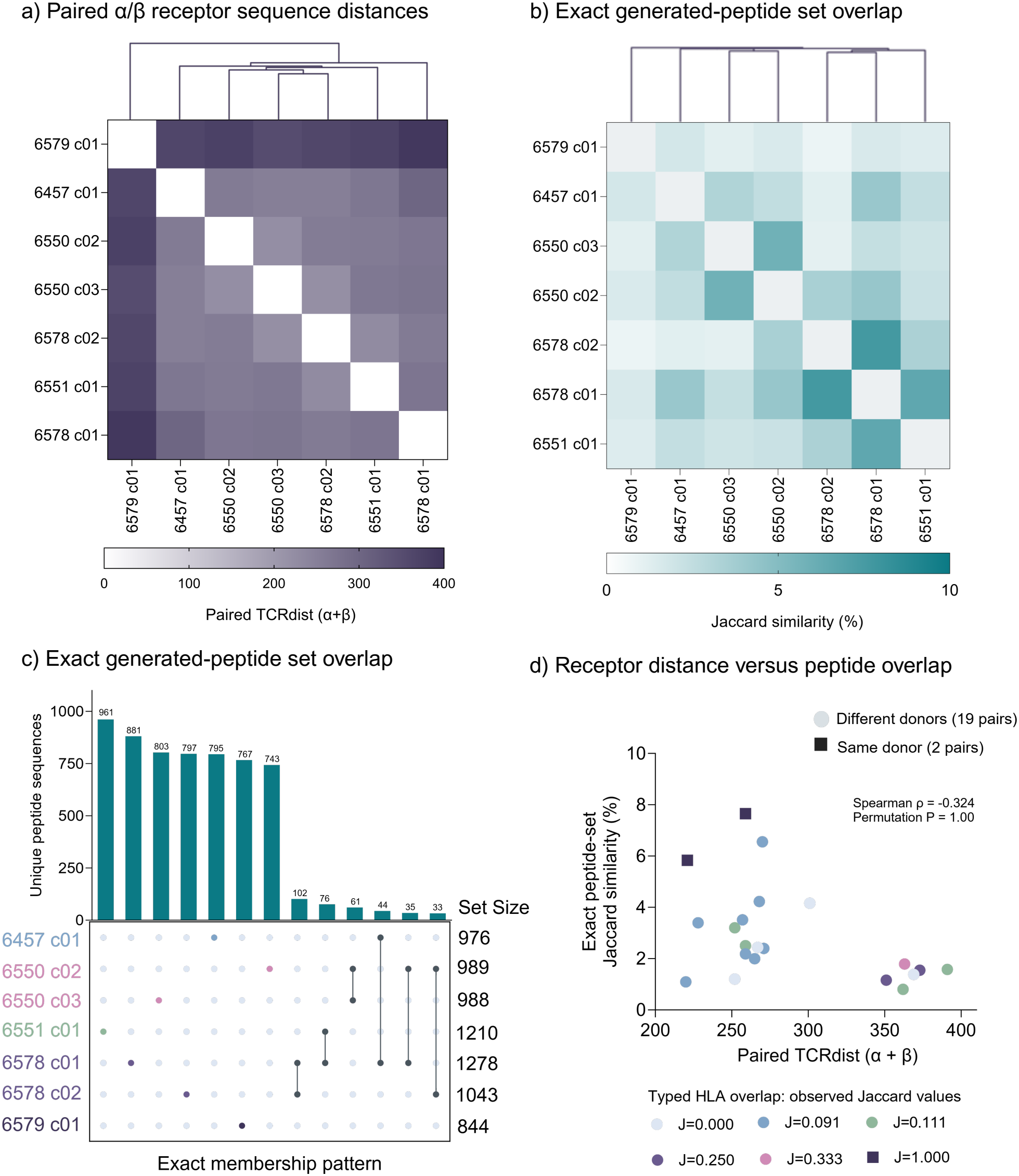
TCR sequence similarity does not dictate overlap in predicted antigen repertoires. (a) Pairwise TCRdist values for 7 T1D clones, summed across the α and β chains. Darker purple indicates greater receptor distance. (b) Exact sequence overlap after donor HLA filtering and exclusion of exact training matches. For each pair, Jaccard similarity (%) is 100 times the number of shared peptides divided by the number of distinct peptides in the union of the 2 filtered sets. Darker teal indicates greater overlap. Self-comparisons are masked. Dendrograms show average-linkage clustering of receptor distances in a and of 1 minus the Jaccard index in b. (c) The 13 largest exact-membership intersections. Each upper bar counts peptides present in exactly the clones indicated by connected dots below. Donor colors identify the clonotypes and their single-clone intersections. The values on the right give each clone’s complete filtered peptide-set size. (d) TCR distance versus peptide overlap for all 21 pairs. Squares denote the 2 within-donor pairs. Circles denote 19 between-donor pairs, colored by overlap of the donors’ typed HLA allele sets. Spearman ρ = −0.324. Two-sided P = 1.00 from all 4 receptor-label permutations within donors.

## Results

### Receptor-guided generation reveals a broad landscape of HLA-compatible antigen candidates

We analyzed 12 expanded CD8 T cell clonotypes from pLNs of 9 donors with or without T1D (Fig. 1a). Of these, 11 exhibited an exhausted transcriptional phenotype consistent with chronic antigen stimulation, and 1 exhibited an activated effector phenotype (6578 c02).^19^ The 7 T1D-derived clonotypes comprised 5–7 cells each (Fig. 1b). The theoretical sequence space for peptides of 8–11 residues encompasses more than 200 trillion possible sequences. To explore this space without a predefined antigen library, we used TRIM to generate peptide candidates directly from full paired TCRαβ variable-region sequences. TRIM generated 23,085 distinct peptides of 8–11 residues for the T1D-derived clonotypes, of which 6,556 passed donor-specific HLA class I filtering and 6,418 remained after exclusion of exact matches to the available training reference (Fig. 1c,d). Peptides of 9 residues predominated in every clonotype and accounted for 4,451 of the 6,418 retained sequences (Fig. 1e). The 5 Tex clonotypes from 4 non-diabetic donors generated 14,738 distinct peptides of 8–11 residues; 3,476 passed the donor HLA filter and 3,372 remained after exact training-reference exclusion (Supplementary Fig. 1).

### TCR sequence similarity does not dictate overlap in predicted antigen repertoires

The 2 closest receptors by paired TCR distance, 6550 c03 and 6578 c02, shared only 1.10% of the distinct peptides in their combined retained set (Fig. 2a,b). The largest overlap was 7.65% for 6578 c01 and c02 from the same donor, followed by 6.55% for 6551 c01 and 6578 c01 from different donors. These pairs also ranked first and second before exact training matches were excluded (8.43% and 7.39%, respectively). Most retained peptides (5,747 of 6,418) were generated by only 1 clonotype, whereas 508 were generated by 2 and 163 by 3 or more (Fig. 2c).

Across all 21 receptor pairs, the association between paired TCR distance and peptide-set overlap was inconclusive (Spearman ρ = −0.324, within-donor permutation P = 1.00; Fig. 2d). Of these, 2 pairs came from the same donor and 19 from different donors. The pair with the greatest peptide overlap, from donor 6578, comprised 1 Tex and 1 Teff clonotype. The 2 receptors were distinct, but both peptide sets had been filtered using the same donor HLA genotype.

### Receptor-guided generation recovers established islet epitopes absent from the training reference

Among the 6,418 retained T1D peptides, TRIM recovered 10 previously reported human epitopes, including 9 in the curated islet class I panel. These were among 38 generated peptides that exactly matched reviewed human proteins. A further search identified 460 peptides with an ungapped human protein near match and 388 with a gap-dependent alignment (Fig. 3a). The categories were not mutually exclusive.

**Figure 3.**
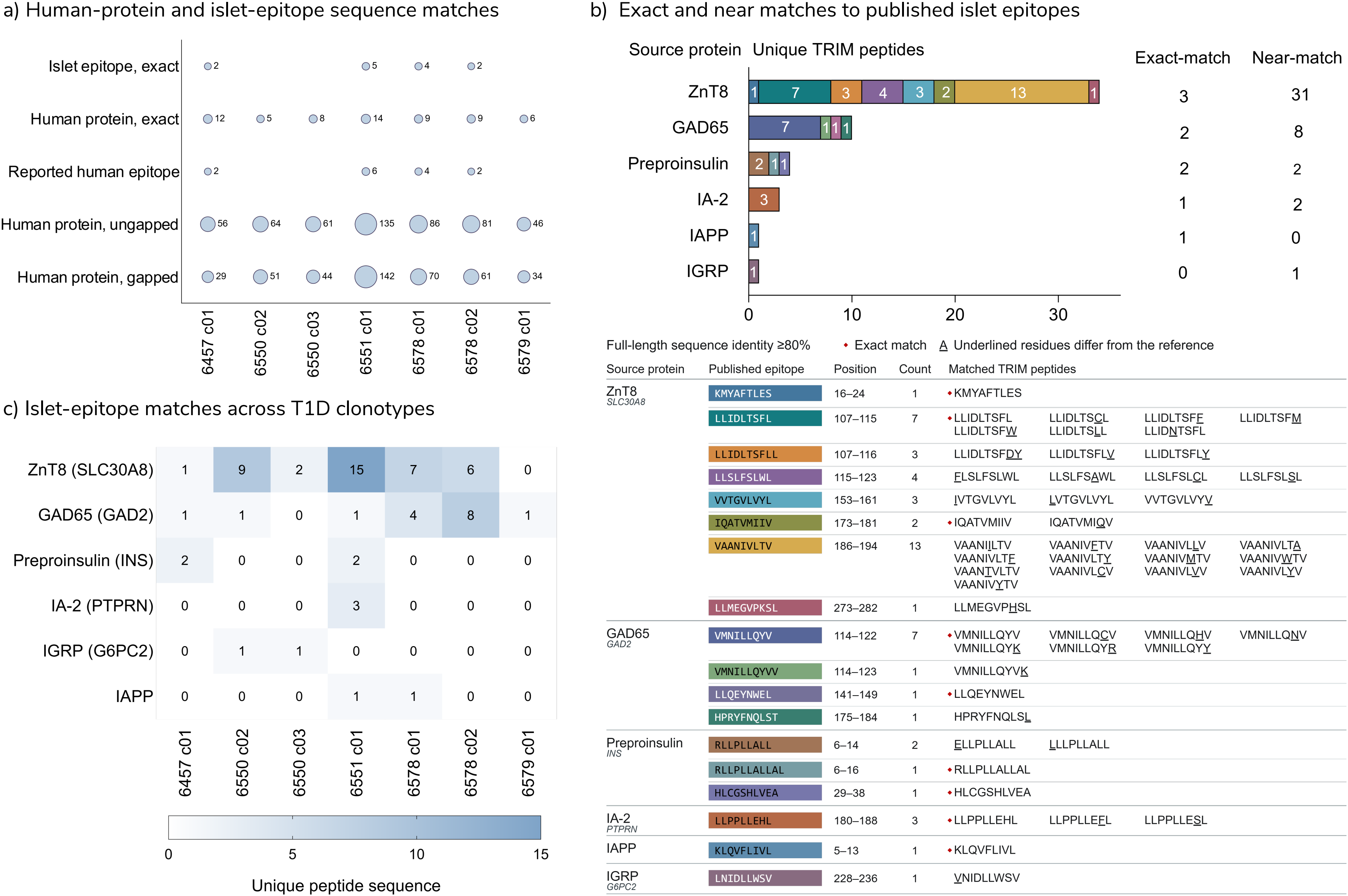
Receptor-guided generation recovers established islet epitopes absent from the training reference. (a) Distinct TRIM peptides per clone with an exact islet epitope, reported human epitope or human protein match, a full-length ungapped human protein near match, or a gap-dependent human alignment. The reviewed human proteome includes islet proteins. A peptide can count in multiple categories. Bubble size encodes the count. All analyses use the 6,418 HLA-passing T1D peptides retained after exact training exclusion. (b) Distribution of 53 distinct generated peptides matching 18 of 124 published class I islet epitopes^20^ at ≥80% full-length ungapped identity. There were 9 exact matches and 44 near matches. Each colored segment denotes 1 reference epitope. The sequence key gives its source position and matching TRIM peptides. Red diamonds indicate exact matches and underlining marks substitutions. (c) Counts by protein family and clone. A shared peptide counts in each clone that generated it. Thus, 13 exact clone-peptide occurrences in a represent 9 distinct sequences in b. ZnT8, zinc transporter 8; GAD65, glutamate decarboxylase 65; IA-2, islet antigen 2; IGRP, islet-specific glucose-6-phosphatase-related protein; IAPP, islet amyloid polypeptide.

**Figure 4.**
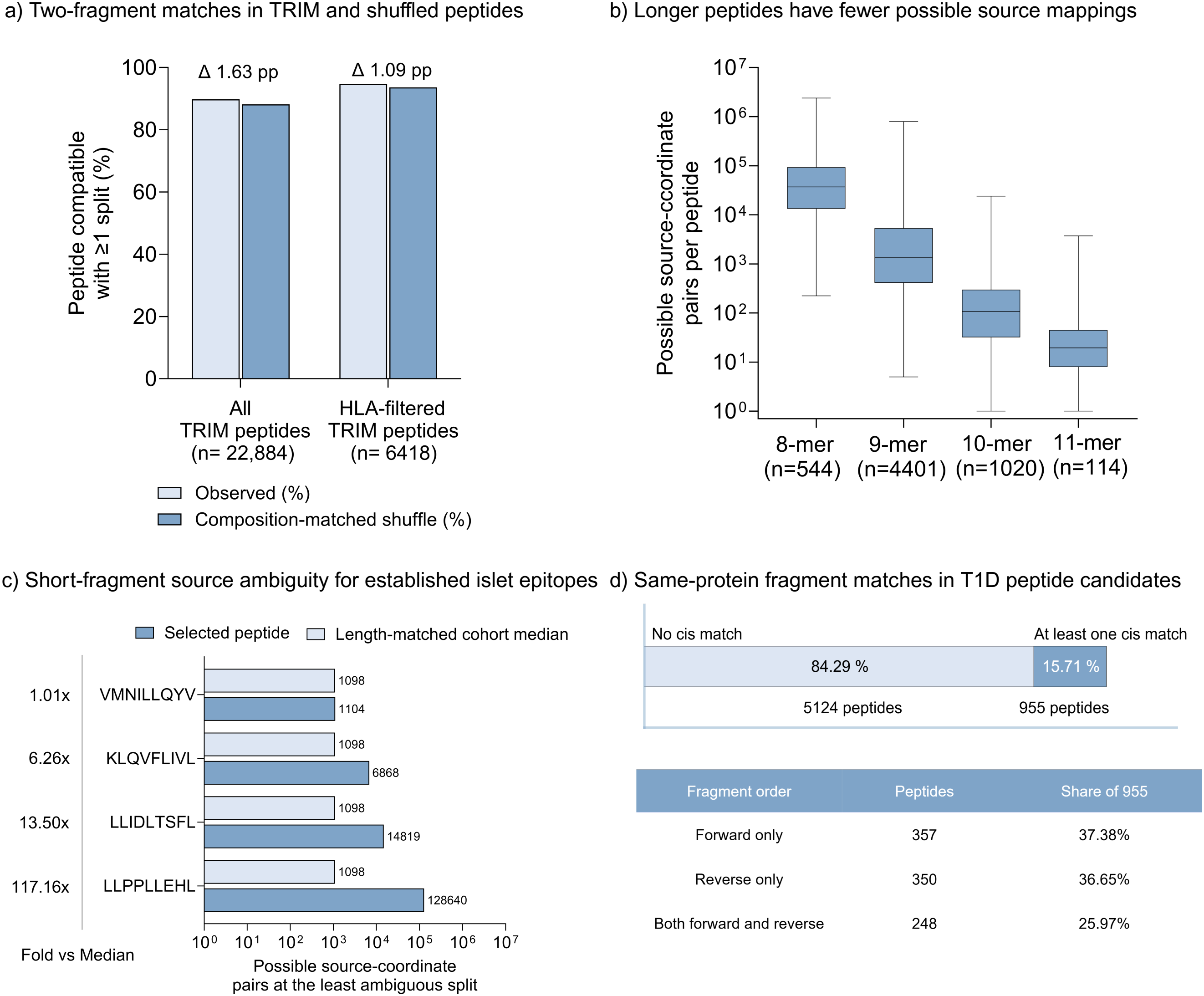
Short-fragment matches alone are insufficient to identify hybrid peptides. (a) Percentages of distinct generated peptides and their composition-matched shuffles with at least 1 split at which both fragments, each at least 4 residues long, occur exactly in human proteins. Pale blue denotes observed peptides and medium blue their shuffles. Both original generated-peptide sets exclude exact matches to the available training reference. The broader set comprises 22,884 peptides, and its HLA-filtered subset comprises 6,418. Each peptide had 1 shuffle of equal length and composition. Shuffles were not HLA-filtered. Observed minus shuffled differences were 1.63 and 1.09 percentage points (two-sided exact paired McNemar tests, Holm-adjusted P = 5.37 × 10⁻¹³ and 0.00098, respectively). (b) Alternative human source-coordinate pairs at the least ambiguous split for each HLA-filtered, split-compatible peptide. A coordinate pair identifies the location of each fragment. Boxes show the interquartile range, horizontal lines the medians and whiskers the range on a logarithmic scale. (c) The 4 generated sequences exactly matching published islet epitopes, compared with the median number of possible source-coordinate pairs for 9-mers in the T1D cohort. These examples illustrate ambiguity even for sequences with known contiguous sources. Ratios divide each candidate’s minimum count of coordinate pairs by its length-specific median. (d) Same-protein (cis) mappings among 6,079 split-compatible peptides. The table partitions the 955 with a cis match by whether the fragments occur in generated order, reverse order or both at different locations.

Across the 7 T1D receptors, 53 distinct generated peptides matched 18 of the 124 published class I islet epitopes,^20^ including 9 exact matches and 44 near matches with ≥80% full-length ungapped sequence identity (Fig. 3b). The 9 exact sequences occurred in 13 clonotype–peptide combinations and were absent from the available training reference. ZnT8 accounted for 34 of the 53 peptides, including 13 mapping to residues 186–194 and 7 to residues 107–115. The other candidates mapped to GAD65 (10), preproinsulin (4), IA-2 (3), IAPP (1) and IGRP (1). Exact matches spanned 5 proteins, while the IGRP candidate was a near match. The distribution varied among receptors: 6551 c01 yielded 15 ZnT8 candidates, whereas the only islet match for 6579 c01 was to GAD65 (Fig. 3c). The published ZnT8 epitope LLIDLTSFL (107–115) was generated by 3 receptors from different T1D donors and passed the donor HLA filter for 6551 c01 and 6578 c01, but not for 6457 c01.

### Short-fragment matches alone are insufficient to identify hybrid peptides

We next asked whether TRIM-generated peptides could be explained by fusion of 2 fragments from human proteins. Before HLA filtering, 20,545 of 22,884 distinct T1D peptides (89.78%) remaining after exact training-reference exclusion could be split into 2 segments of at least 4 residues that each matched a human protein. The same was true of 20,172 composition-matched shuffles (88.15%), a difference of 1.63 percentage points (Holm-adjusted P = 5.37 × 10^-13^). Among the 6,418 HLA-filtered peptides, 6,079 generated sequences (94.72%) and 6,009 of their composition-matched shuffles (93.63%) had a compatible split (difference, 1.09 percentage points; Holm-adjusted P = 0.00098; Fig. 4a). Thus, despite the sequence-level differences, two-fragment matches were almost as common in the shuffled peptides as in the TRIM-generated peptides.

The number of possible source-coordinate pairs fell sharply with peptide length. Even at the least ambiguous split, the median number was 36,997.5 for an 8-mer, 1,098 for a 9-mer, 108 for a 10-mer and 19.5 for an 11-mer (Fig. 4b). Compatible splits occurred for all 7 T1D clonotypes. Notably, 4 TRIM-generated sequences that matched published islet epitopes exactly also had between 1,104 and 128,640 possible two-fragment assignments at their least ambiguous splits, compared with a cohort median of 1,098 for 9-mers (Fig. 4c). Of the 6,079 split-compatible, HLA-filtered T1D peptides, 955 (15.71%) had at least 1 possible same-protein (cis) source: 357 in forward order only, 350 in reverse order only and 248 in both orders at different locations (Fig. 4d). These sequence arrangements indicate possible sources rather than detected hybrid peptides.

### Training overlap disproportionately affects recovery of microbial epitopes

Exclusion of exact training-reference matches removed only 138 of 6,556 HLA-filtered T1D peptides (2.1%), but reduced exact matches to published microbial epitopes from 174 to 68 and exact matches to reviewed microbial proteins from 143 to 46 (Fig. 5a). Ungapped microbial protein near matches declined from 1,699 to 1,631, and gap-dependent associations from 1,810 to 1,769.

**Figure 5.**
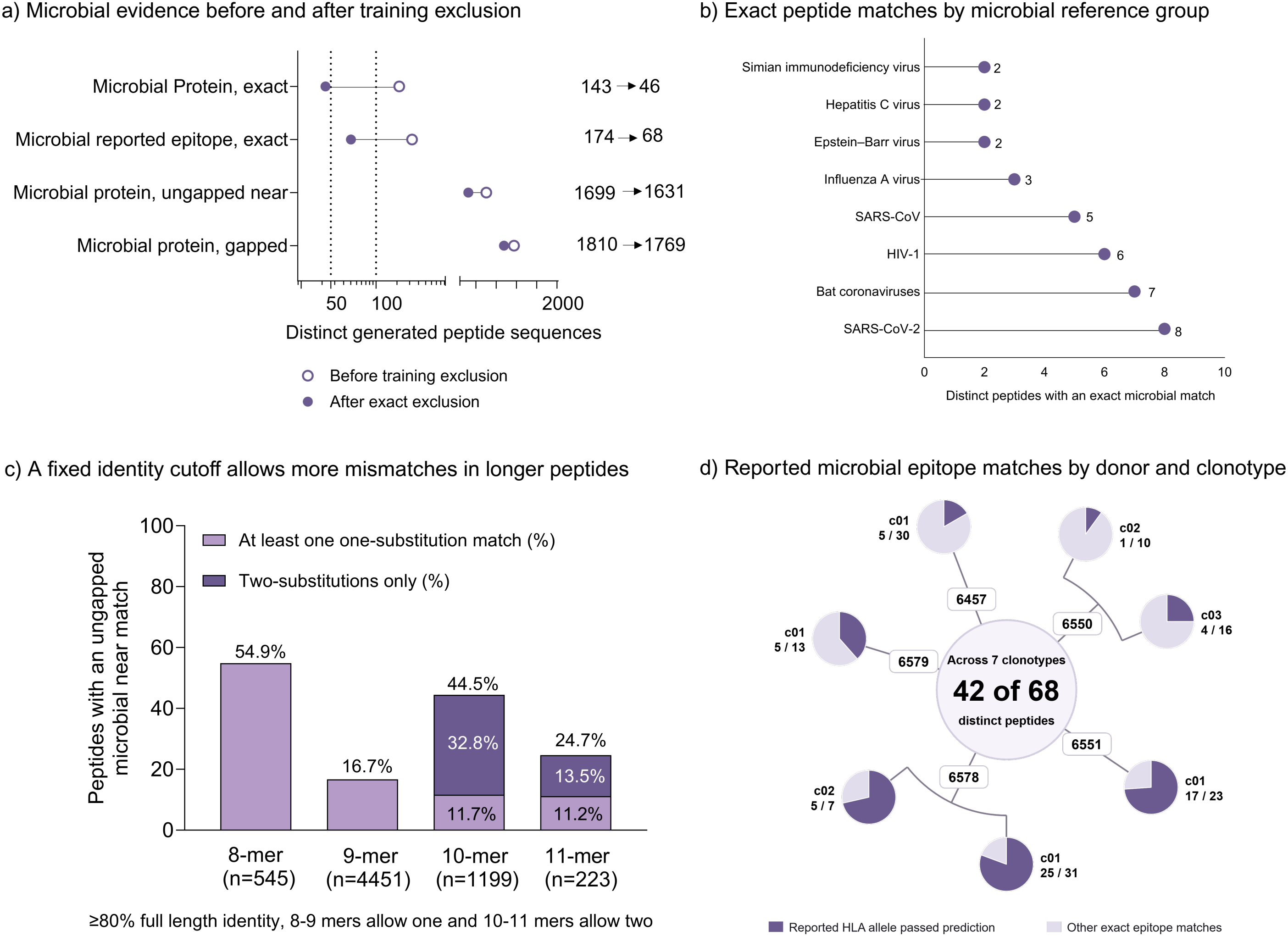
Training overlap disproportionately affects recovery of microbial epitopes. (a) Exact matches to reported microbial epitopes and reviewed microbial proteins, ungapped protein near matches and exploratory gap-dependent alignments. Open circles represent the 6,556 HLA-filtered T1D peptides before exact training exclusion and filled circles the 6,418 retained after exclusion. Each point counts distinct generated peptides and categories overlap. Exact matches to reported microbial epitopes decreased from 174 to 68, and exact matches to reviewed microbial proteins decreased from 143 to 46. (b) The 8 microbial reference groups with at least 2 exact protein matches after exclusion. A peptide shared across reference groups contributes to the count for each group; these matches do not identify the organism a donor encountered. (c) Fraction of peptides at each length with an ungapped near match at ≥80% identity. Light purple denotes at least 1 one-substitution match. Dark purple denotes at least 1 two-substitution match but no one-substitution match. Denominators are 545, 4,451, 1,199 and 223 peptides for lengths 8 through 11. (d) Exact matches to reported microbial epitopes by clone and donor after exact training exclusion. The numerator of each fraction counts peptides for which a reported restricting HLA allele also passed donor binding prediction. The denominator counts all exact reported microbial epitope matches for that clone. The center shows the pooled count of distinct peptides (42 of 68).

Identical peptide sequences could occur in proteins from multiple microbial groups. The matches included 8 distinct peptides from SARS-CoV-2 proteins, 7 from bat coronavirus proteins, 6 from HIV-1 proteins and 5 from SARS-CoV proteins; the same sequence could contribute to multiple groups (Fig. 5b). The fraction with an ungapped microbial near match varied with length: 54.9% for 8-mers, 16.7% for 9-mers, 44.5% for 10-mers and 24.7% for 11-mers. Part of this variation reflects the length-dependent identity threshold: 32.8% of 10-mers had a two-substitution match and no one-substitution match, a category not permitted for 8- or 9-mers (Fig. 5c).

For 42 of the 68 exact matches to reported microbial epitopes, the published restricting HLA allele was present in a donor whose receptor generated the peptide, and the peptide passed binding prediction for that allele (Fig. 5d). Of these 42 peptides, 28 differed by 1 residue from the same cytomegalovirus (CMV) pp65 epitope in the training reference. After exclusion of sequences within 2 substitutions of any same-length training-reference sequence, 9 donor-HLA-concordant microbial epitopes remained.

### Receptor-guided antigen discovery reveals candidate molecular mimics between human and microbial proteins

Of the 6,418 retained T1D peptides, 78 matched closely related human and microbial source sequences; 16 were linked to 1 of the 6 prespecified islet autoantigens. Each generated peptide met the ≥80% full-length ungapped identity criterion against both source fragments, which also met this criterion against each other. After further exclusion of peptides within 2 substitutions of a same-length sequence in the training reference, 60 qualifying peptides remained, including 12 of the 16 islet-linked peptides (Fig. 6a).

**Figure 6.**
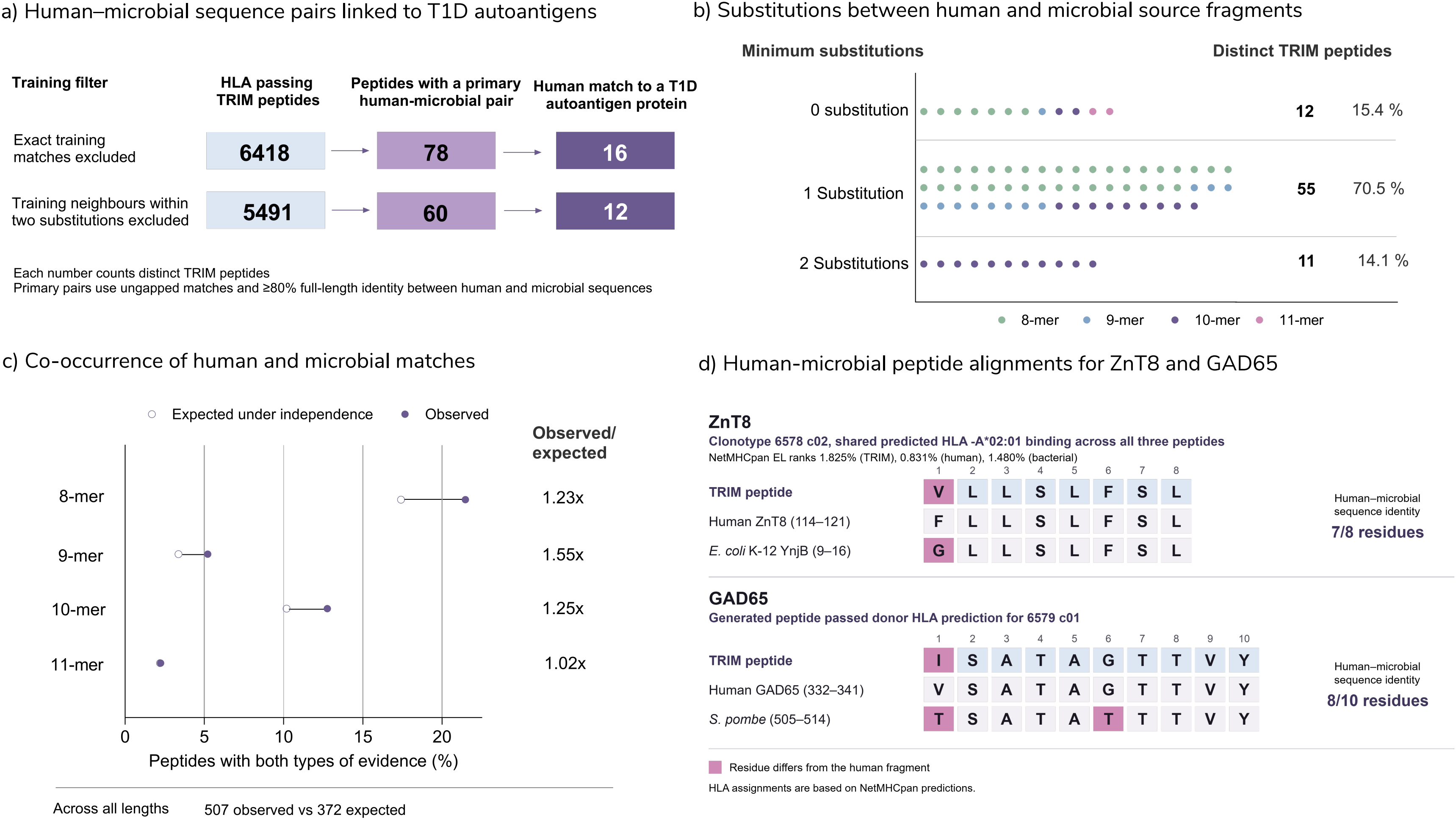
Receptor-guided antigen discovery reveals candidate molecular mimics between human and microbial proteins. (a) Distinct HLA-passing T1D peptides retained after each training filter, with at least 1 primary source pair, and with a pair involving 1 of 6 islet autoantigens. A primary pair requires ≥80% full-length ungapped identity in the generated-human, generated-microbial and human-microbial comparisons. The upper row excludes exact training matches. The lower row also excludes peptides within 2 substitutions of a same-length training sequence. (b) Each dot denotes 1 of the 78 generated peptides with a primary pair in the upper row of a, including the 16 with an islet-autoantigen source. Colors identify peptide length. The smallest human-microbial substitution count across all qualifying pairs is shown per peptide. A substitution count of 0 means that the 2 source fragments are identical to each other, not necessarily to the generated peptide. (c) Observed fraction with any human and any microbial sequence evidence, compared with the product of their marginal frequencies at each peptide length. Across lengths, 507 peptides had both types of evidence versus 372 expected. The source fragments need not match each other for this calculation. (d) Representative generated peptide and natural human–microbial sequence alignments. For clonotype 6578 c02, the generated peptide VLLSLFSL, human ZnT8 114–121 (FLLSLFSL) and *E. coli* K-12 YnjB 9–16 (GLLSLFSL) all passed predicted binding to HLA-A*02:01. For clonotype 6579 c01, the generated peptide ISATAGTTVY passed donor HLA prediction and was a near match to human GAD65 332–341 and a *Schizosaccharomyces pombe* fragment. Pink marks residues differing from the human sequence. Fractions show the identity between the human and microbial fragments (7/8 and 8/10 residues).

**Figure 7.**
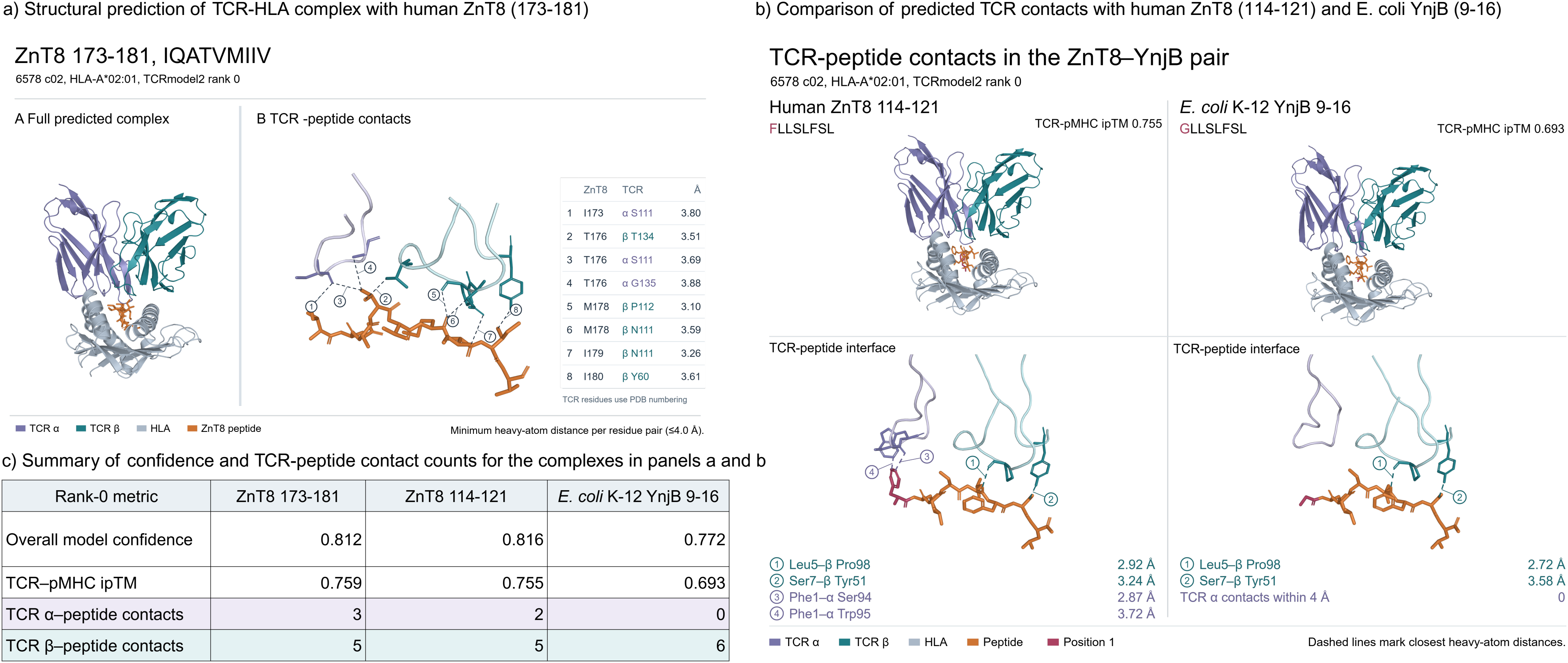
Structural models predict shared TCR contacts for a human–microbial peptide pair. All structures are top-ranked (rank 0) TCRmodel2 predictions^26^ for T1D clonotype 6578 c02 with HLA-A*02:01. TCRα, TCRβ, HLA and peptide are shown in purple, teal, blue-grey and orange, respectively. (a) Full predicted complex with human ZnT8 173–181 (IQATVMIIV) and a close-up of the TCR–peptide interface. Numbered dashed lines identify 8 residue-pair contacts, with corresponding minimum heavy-atom distances listed in the table. ZnT8 residues use source-protein numbering and TCR residues use model PDB numbering. (b) Side-by-side views of the predicted complexes with human ZnT8 114–121 (FLLSLFSL) and E. coli K-12 YnjB 9–16 (GLLSLFSL), aligned on HLA Cα atoms. Magenta highlights the residue differing at peptide position 1. The close-ups illustrate 2 shared TCRβ contacts (Leu5–Pro98 and Ser7–Tyr51) and 2 contacts between human peptide Phe1 and TCRα (Ser94 and Trp95). No TCRα–peptide contacts were detected within the distance cutoff in the bacterial model. Peptide residues are numbered from the peptide N terminus and TCR residues use variable-domain sequence numbering. (c) Overall model confidence, TCR–pMHC interface predicted TM score (ipTM), and TCRα– and TCRβ–peptide contact counts for the 3 complexes. A residue pair was counted when its minimum heavy-atom distance was ≤4.0 Å; the table counts all qualifying pairs in each model.

For 12 of the 78 generated peptides, the closest human and microbial source sequences were identical; for 55 they differed at 1 residue and for 11 at 2 (Fig. 6b). A single generated peptide exactly matched both human glial fibrillary acidic protein (GFAP) and a bacterial peptide-chain release factor. None of the 16 islet-linked candidates had identical human and microbial source fragments, although 6 exactly matched the human fragment. Among the islet-linked candidates, TRIM generated VLLSLFSL for clonotype 6578 c02. This sequence differed at position 1 from both human ZnT8 114–121 (FLLSLFSL) and *E. coli* K-12 YnjB 9–16 (GLLSLFSL), and all 3 peptides passed the predicted binding filter for HLA-A*02:01 (Fig. 6d). A second example, from 6579 c01, was ISATAGTTVY, which resembled both human GAD65 332–341 (VSATAGTTVY) and a *Schizosaccharomyces pombe* protein fragment (TSATATTTVY). The natural sequences differed at 2 of 10 residues; the generated peptide passed the donor HLA filter (Fig. 6d).

Beyond these closely related human–microbial pairs, 507 of the 6,418 retained T1D peptides had both human and microbial sequence matches. On the basis of the 2 marginal match frequencies within each peptide length, 372 would be expected under independence (observed-to-expected ratio, 1.36; Fig. 6c). This comparison measures co-occurrence of human and microbial sequence matches, rather than similarity between the 2 natural sequences; the expectation accounts for peptide length but not composition or representation of protein families in the reference databases.

Receptor-guided antigen discovery in non-diabetic donors similarly yielded islet-related and microbial peptides, as well as candidate human–microbial pairs and peptides compatible with two-fragment origins (Supplementary Fig. 2a–d). Excluding close training-reference neighbors reduced HLA-concordant microbial epitope matches in both groups (Supplementary Fig. 2c). Donor-level comparisons revealed no statistically significant differences in the frequency of human–microbial pairs or islet-linked pairs between the groups (Supplementary Fig. 2d).

### Structural models predict shared TCR contacts for a human–microbial peptide pair

To examine candidate ligands in the context of the receptor and HLA molecule, we modeled 3 complexes for clonotype 6578 c02 with HLA-A*02:01 using TCRmodel2.^26^ The first peptide, IQATVMIIV, was an exact match to the reported HLA-A*02:01-restricted ZnT8 epitope at residues 173–181. The top-ranked model contained 8 TCR–peptide residue-pair contacts within 4.0 Å, spanning 5 of the 9 peptide positions, and had a TCR–pMHC interface predicted TM score (ipTM) of 0.759 (Fig. 7a,c). We then modeled the natural human and bacterial peptides from the ZnT8–YnjB pair (Fig. 6d), holding the receptor and HLA allele constant. The top-ranked human and bacterial models had TCR–pMHC ipTM scores of 0.755 and 0.693, respectively (Fig. 7b,c). The 2 models shared 5 TCRβ–peptide contacts involving peptide positions 4–7, including Leu5–Pro98 and Ser7–Tyr51. In contrast, Phe1 of the human peptide contacted TCRα Ser94 and Trp95, whereas the bacterial peptide had no TCRα–peptide contacts within the distance cutoff. The Leu5–Pro98 contact recurred in 4 of 5 models for each peptide. These models suggest how shared TCRβ contacts could accommodate both peptides while their differing first residues alter contacts with TCRα.

### Receptor-guided ZnT8 epitope recovery aligns with donor autoantibody status

Because serological data were not used for peptide generation or HLA filtering, we compared the resulting peptide matches with independently measured autoantibody status for the 4 corresponding islet antigen families. All 4 ZnT8-autoantibody-positive T1D donors had at least 1 candidate matching a published ZnT8 epitope, whereas the sole ZnT8-autoantibody-negative donor (6579) had none (Fig. 8a,b). This pattern did not extend to the other antigens. GAD65 matches occurred in all 5 donors, including 2 without GAD65 autoantibodies. Donor 6578, for example, had 8 GAD65 matches despite negative GAD65 serology, but no IA-2 match despite positive IA-2 serology.

**Figure 8.**
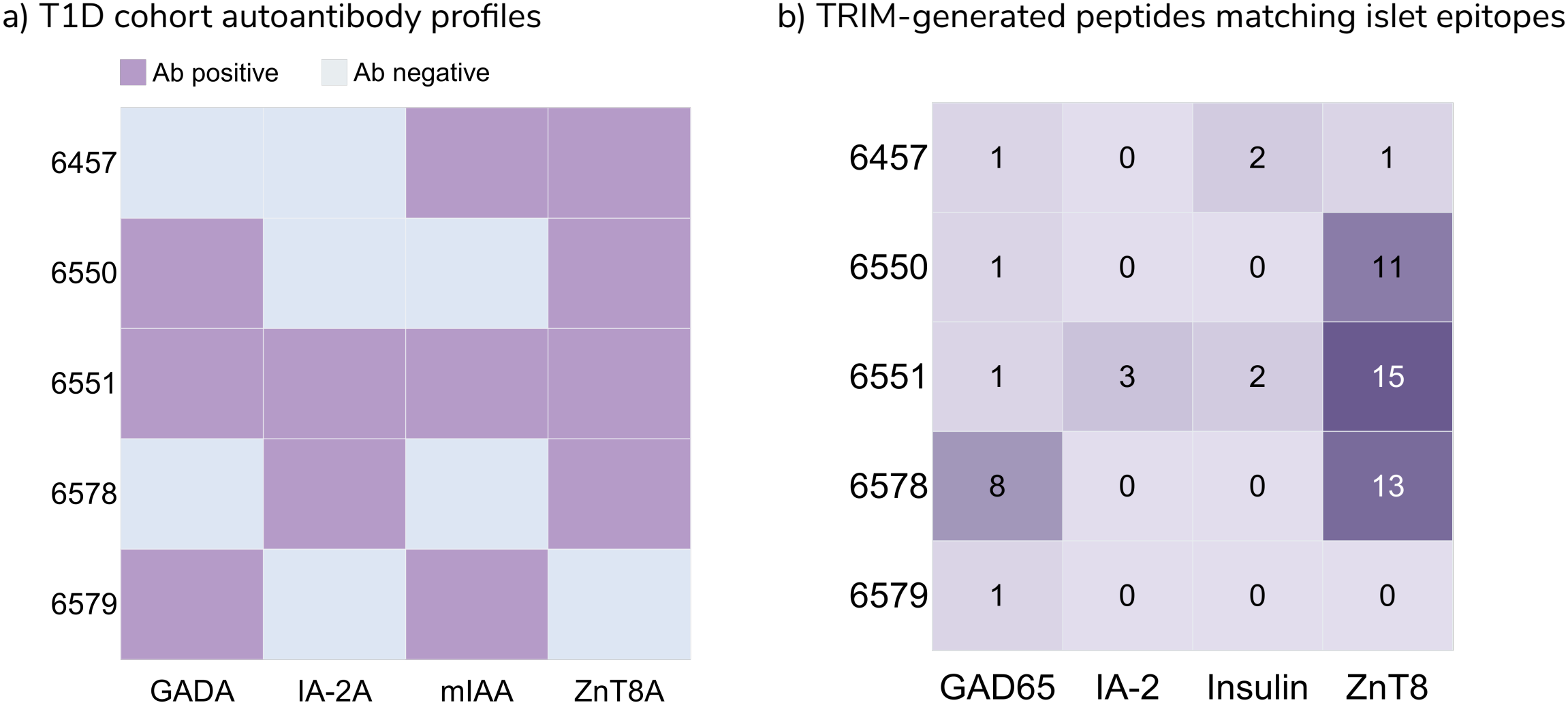
Receptor-guided ZnT8 epitope recovery aligns with donor autoantibody status. (a) Autoantibody status of 5 T1D donors for GAD65 (GADA), IA-2 (IA-2A), insulin (mIAA, microinsulin autoantibody assay) and ZnT8 (ZnT8A). Purple indicates positive status and pale blue negative status. (b) Counts of generated peptides matching published epitopes from the 4 corresponding antigen families at ≥80% full-length ungapped identity. Each peptide counts once per donor and antigen after donor HLA filtering and exact training exclusion. Donor order matches a.

## Discussion

Single-cell studies have made it possible to identify expanded T cell clonotypes in human tissues and describe their differentiation states, yet determining their antigen specificity remains a major obstacle to understanding the biology of these cells. Recent experimental work has shown the value of starting with expanded human tissue-associated TCRs of unknown specificity to identify their targets.^27^ Here we approached the same problem computationally using TRIM. Without supplying a predefined antigen library, we generated peptide candidates from the full paired TCRαβ variable regions and then used the donor’s HLA genotype and sequence-source mapping to prioritize possible ligands. Recovery of 9 published islet epitopes absent from the available training reference, including a ZnT8 epitope generated by 3 distinct receptors, shows how a search beginning with tissue-derived TCRs can lead to naturally encoded antigen candidates. In addition, the ZnT8–YnjB example illustrates how the same workflow can identify related self and microbial sequences in a defined receptor–HLA context.

Among the islet epitope matches, ZnT8 was the most frequently represented source protein (34 of 53 peptides), including 13 sequences related to residues 186–194. ZnT8-reactive CD8 T cells have been found in donors with and without T1D, with disease-associated differences in their accumulation in pancreatic tissue.^17^ Islet-reactive T cells are also known to target naturally presented β-cell peptides, and preproinsulin-reactive CD8 T cells can kill human β cells.^18,21,28^ These studies provide biological context for the candidate antigens identified here. The distribution of matches across proteins also reflects the available reference epitopes and the sequence preferences of the model, so it cannot by itself establish an immunodominance hierarchy or the antigen responsible for expansion of a given clone.

The relationship between receptor sequence similarity and the antigenic landscape is another question that becomes accessible through receptor-guided generation. Paired TCR sequences contain features associated with epitope specificity.^29^ In our analysis, however, the closest pair by TCR distance shared only 1.10% of its retained peptide set, and the 2 highest-overlap pairs involved both within-donor and between-donor comparisons. The highest-overlap pair comprised a Tex and a Teff clonotype from donor 6578. These observations suggest that neither TCR distance nor cell state alone explains the overlap of predicted ligand repertoires. The common HLA filter applied to receptors from the same donor may also contribute to the similarity.

The microbial analysis highlights the effect of training data on open-ended peptide generation. Although only 2.1% of HLA-filtered T1D peptides exactly matched the available training reference, their removal reduced exact microbial epitope matches from 174 to 68. Furthermore, 28 of the 42 remaining HLA-concordant microbial matches differed by only 1 residue from a single CMV pp65 training-reference peptide. This is consistent with the dependence of TCR specificity predictors on the representation of epitopes during training.^30^ Of these 42 HLA-concordant microbial matches, 9 nevertheless persisted after exclusion of close training-reference neighbors. Importantly, training-proximal sequences may still be functional ligands, as studies of designed peptide agonists have shown.^13^ Comparing the complete and training-filtered candidate sets therefore helps distinguish recovery of familiar peptide families from candidates less closely related to the available training sequences. A peptide conserved across microbial taxa may represent a shared antigenic sequence rather than a marker of exposure to any one organism.

TCR cross-reactivity is central to adaptive immunity, and in autoimmunity it provides one possible link between microbial and self-antigens. Previous studies have demonstrated cross-recognition of insulin-derived and microbial peptides.^3,4^ Our analysis identified 16 candidate islet–microbial relationships, 12 of which persisted after exclusion of close training-reference neighbors. In the ZnT8–YnjB example, the human and bacterial peptides differ only at residue 1 and were both predicted to bind the same donor HLA allele. Structural modeling further suggested that the 2 peptides may preserve several contacts with TCRβ while differing in their contacts with TCRα (Fig. 7b,c). The comparison gives a specific hypothesis about how this receptor might recognize related natural peptides. It does not establish cross-reactivity or whether either peptide was presented or encountered *in vivo*; those questions require functional and biological evidence.

The same receptor-guided search also offers a way to explore peptides that do not map to a single contiguous protein sequence. Hybrid insulin peptides have been detected in islets and recognized by pathogenic CD4 T cells,^23,24^ but assigning a spliced peptide to its source proteins is challenging because short fragments are common throughout the proteome.^31^ In our analysis, nearly 94% of composition-matched shuffles of HLA-filtered T1D peptides had at least one compatible two-fragment assignment. Even peptides with an established contiguous protein source had thousands of possible alternative fragment pairs. For the short 8–11-residue class I peptides examined here, fragment matching alone therefore cannot reliably assign a fusion product to its source proteins. Precursor processing, protein localization and direct evidence of peptide formation can help prioritize candidate hybrid antigens. Whether the same fragment-matching strategy is more informative for longer class II peptides, where longer constituent fragments may reduce source ambiguity, remains to be tested.

Because the analyzed receptors were linked to individual donor records, we could compare candidate antigen profiles with other measures of immune activity. ZnT8 is an established autoantibody target in T1D.^32^ In our 5 T1D donors, ZnT8 peptide matches coincided with ZnT8 autoantibody status even though the antigen search was independent of serology. This concordance links receptor-derived antigen predictions to an independently measured humoral response in individual donors. The discordance for GAD65 and IA-2 further illustrates the value of examining T and B cell responses to the same antigens within an individual. Previous studies have linked features of exhaustion in islet-reactive CD8 T cells to disease progression and described distinct T cell states in pLNs.^19,33^

The identification of islet-related candidates in donors with and without T1D is consistent with the presence of islet-reactive T cells in individuals without diabetes.^17,18^ The small number of donors, unequal numbers of clonotypes and incomplete class I HLA typing limit disease-group comparisons. More generally, a candidate peptide can reflect receptor-conditioned generation, HLA selection and sequence preferences learned from the training data. Our analysis distinguishes sequence matches, predicted HLA compatibility and training-reference overlap, but it does not yet establish receptor–ligand recognition for the cohort. Testing prioritized peptides against their nominated receptors and against other receptors in the same HLA context will be important for determining how much receptor-specific information the workflow captures.

## Conclusion

By starting with the full paired variable regions of tissue-derived TCRs rather than with a predefined antigen library, TRIM allows native self, microbial and potential noncanonical antigen candidates to be investigated within the same donor-specific HLA context. This receptor-directed strategy complements immunopeptidomics and experimental antigen screens by providing defined peptide candidates for individual human TCRs of unknown specificity. Although we applied the approach to pancreatic-draining lymph nodes, it can be extended to other human tissues and diseases in which the antigenic targets of expanded T cells remain unknown.

## Author contributions

V.S. led the cohort analysis, interpreted the results, prepared the figures and wrote the first draft. L.Y. developed TRIM and performed receptor-conditioned peptide generation for the cohort. S.M.G. and L.D.P. curated the paired receptor sequences for antigen discovery. L.D.P. and T.M.B. contributed the pancreatic lymph node cohort data and advised on donor and cell-state annotations. J.Y.O. performed the differential-expression analysis of the pancreatic spatial-transcriptomic data. T.M.B. supervised the University of Florida contribution. M.A. and B.A. co-led the biological study; A.Y. directed the computational modeling, and B.A. led the integration of cohort biology and antigen discovery and the preparation of the manuscript. M.A., A.Y. and B.A. jointly supervised the study.

## Funding

This study was supported by the National Institute of Allergy and Infectious Diseases of the National Institutes of Health (DP2AI154451 to B.A., P01AI042288 to T.M.B. and K99AI202086-01 to L.D.P.) and startup funds from The Ohio State University to M.A. This research was performed with additional support from the Network for Pancreatic Organ donors with Diabetes (nPOD; RRID:SCR_014641), a collaborative type 1 diabetes research project supported by Breakthrough T1D and The Leona M. & Harry B. Helmsley Charitable Trust (Grant#3-SRA-2023-1417-S-B). The content and views expressed are the responsibility of the authors and do not necessarily reflect the official view of nPOD. Organ Procurement Organizations (OPO) partnering with nPOD to provide research resources are listed at https://npod.org/for-partners/npod-partners/.

## Data availability

The source pLN single-cell transcriptomic and paired TCR sequencing data are available in the Gene Expression Omnibus (GSE298811).

## Supporting information

Supplementary Data 1-T1D and non-diabetic donor and clonotype information

Supplementary Data 2-Human protein and islet epitope matches

Supplementary Data 3-Microbial peptide matches

Supplementary Data 4-Hybrid peptide matches and shuffled controls

Supplementary Data 5 - Human-microbial peptide pairs

Autoantibody information of T1D cohort

---

**Supplementary Figure 1.**
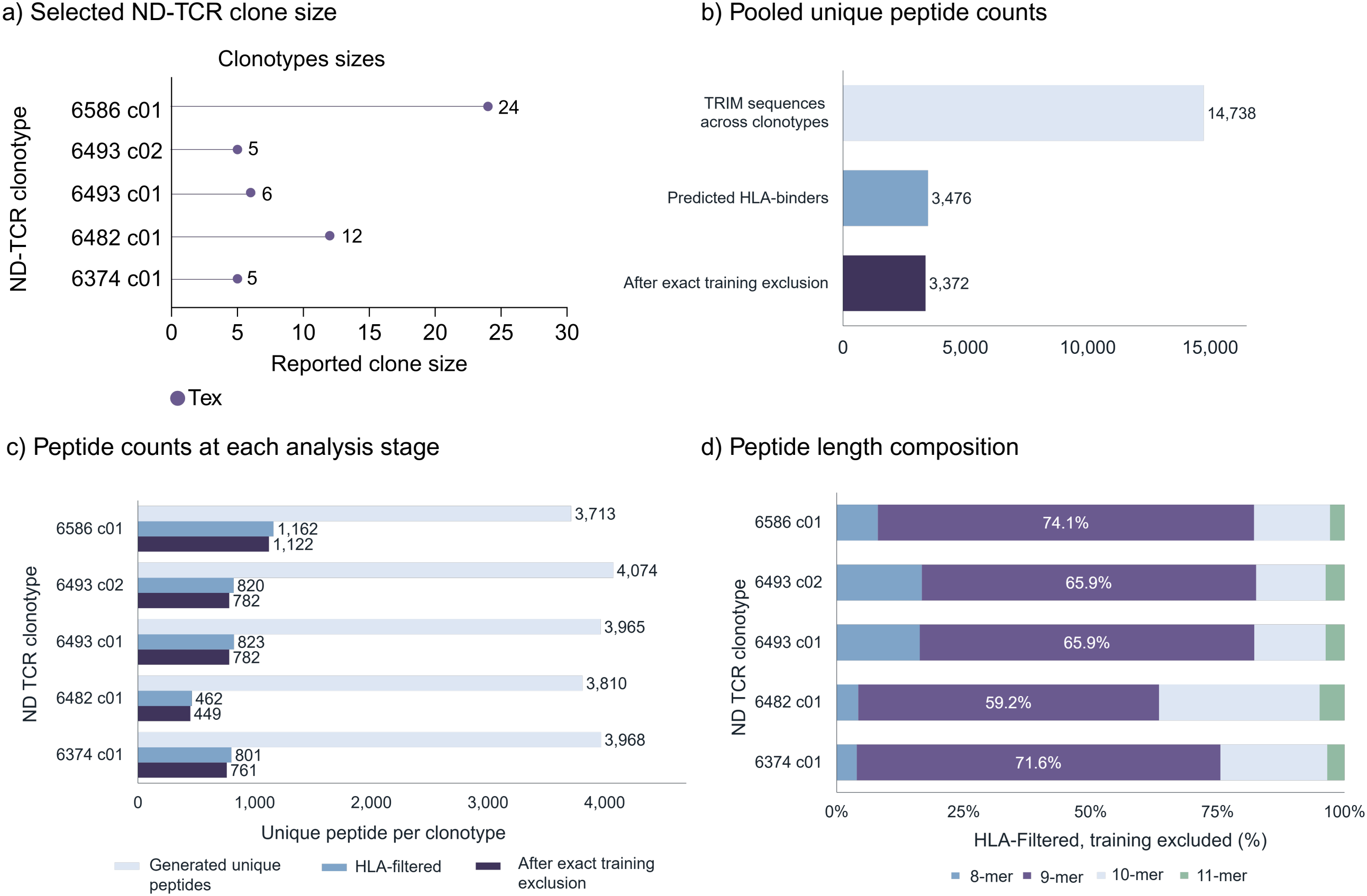
Expanded CD8⁺T cell clonotypes and TRIM-generated peptide profiles in non-diabetic donors. (a) Reported cell counts for 5 expanded clonotypes from the pancreatic-draining lymph nodes of 4 non-diabetic donors. All 5 clonotypes were annotated as exhausted CD8⁺T cells (Tex) and ranged in size from 5 to 24 cells. (b) Pooled counts of distinct TRIM-generated peptides across the 5 clonotypes. Of 14,738 eligible 8–11-mers, 3,476 passed donor HLA filtering and 3,372 remained after exclusion of exact matches to the training reference. HLA filtering required a NetMHCpan 4.1b eluted-ligand percentile rank of ≤2.0% for at least 1 typed HLA class I allele of the donor whose clonotype generated the peptide. Each sequence was counted once per stage in the pooled analysis. (c) Counts of distinct peptide sequences within each clonotype at the same 3 stages. A peptide generated by multiple clonotypes contributes to each of their counts. (d) Peptide length composition within each clonotype after donor HLA filtering and exact training-match exclusion. Each bar represents all retained peptides for that clonotype. Colors indicate peptide length, and the labels within the purple segments give the percentage of 9-mers.

**Supplementary Figure 2.**
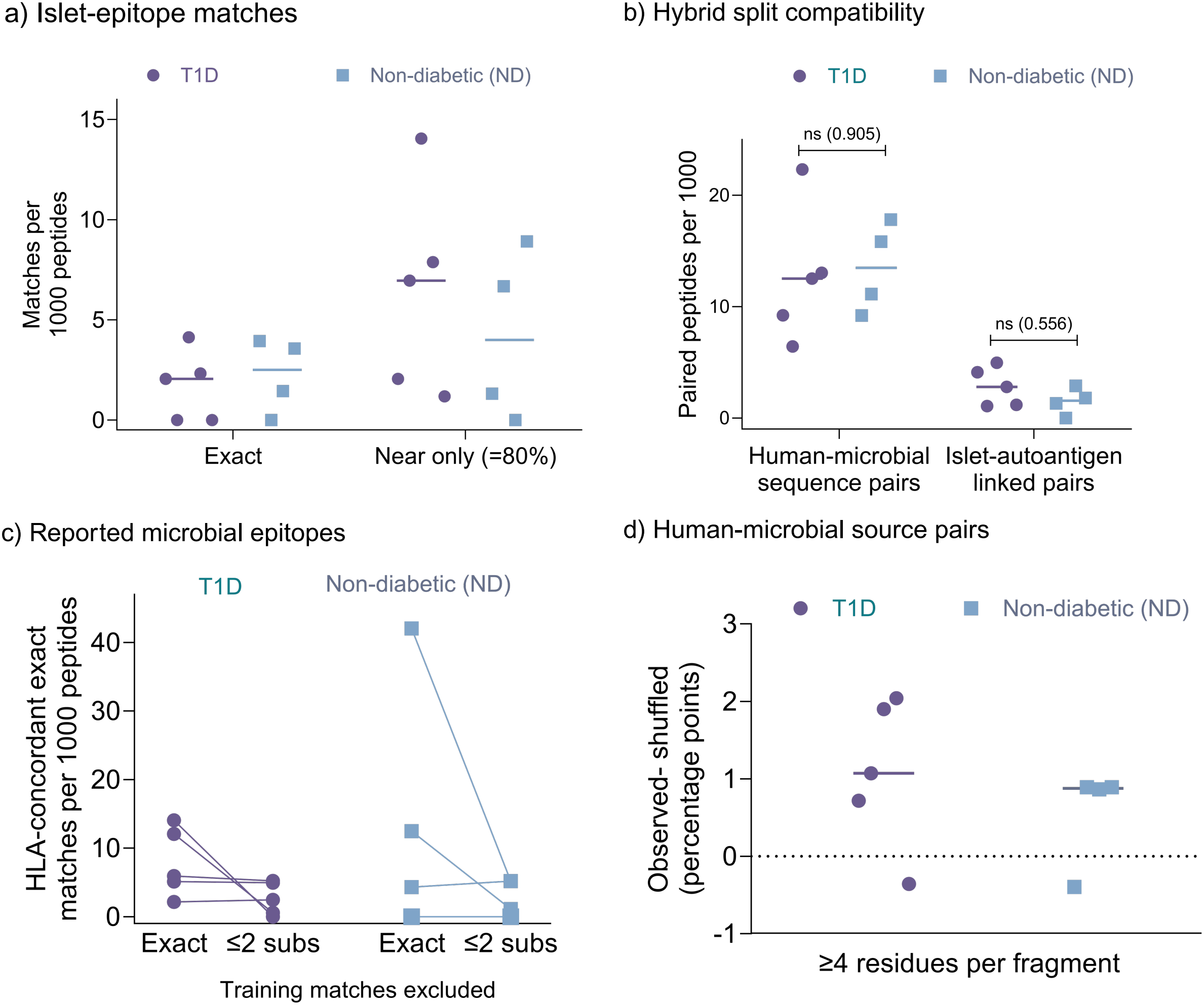
Donor-level comparison of islet, two-fragment, microbial and paired candidates. Purple circles denote 5 T1D donors (7 clones) and blue squares 4 non-diabetic donors (5 Tex clones). Each point represents 1 donor per condition. Shared peptide sequences count once per donor. Horizontal bars in a, b and d show group medians. (a) Exact and near-only matches to the 124 published class I islet epitopes used in Fig. 3, expressed per 1,000 donor HLA-passing peptides after exact training-reference exclusion.^20^ Near-only matches require ≥80% full-length ungapped identity and exclude exact matches to this panel. (b) Within-donor difference in percentage points between the fraction of generated peptides and the fraction of their paired shuffles with a compatible two-fragment human source. Positive values indicate more splits among generated sequences. (c) Exact reported microbial epitopes with a concordant HLA allele per 1,000 peptides retained by each training filter. Lines connect the same donor. (d) Number of generated peptides with any qualifying human–microbial pair or an islet-autoantigen-linked pair, expressed per 1,000 retained peptides. Two-sided exact donor-label rank tests gave nominal P = 0.905 and 0.556, respectively, as shown in the panel (Holm-adjusted P = 1.000 for both). Unless stated otherwise, denominators are unique donor HLA-passing peptides after exact training exclusion. The full paired α- and β-chain variable-domain sequences were used for all included clonotypes in both cohorts. Panels a–c are descriptive.

## Notes

### Competing Interest Statement

The authors have declared no competing interest.

